# Age-associated remodelling of peripheral immune cell states and circulating inflammatory proteins in childhood

**DOI:** 10.64898/2026.11.29.770087

**Authors:** Mei R.M. Du, Liam Gubbels, Karen Davies, Louise King, Hannah Walker, Anson Tsz Chun Wong, Boris Novakovic, Richard Saffery, Eric Levi, Mirana Ramialison, Sarath C. Ranganathan, Fernando J. Rossello, Shivanthan Shanthikumar, Melanie R. Neeland

## Abstract

Children differ from adults in their susceptibility to disease and their immune responses, yet age-associated changes in the healthy paediatric immune system remain incompletely characterised. Here, we used single cell transcriptomic profiling of peripheral blood mononuclear cells from 60 children aged 1–16 years and plasma proteomics to define how cellular and systemic immune states change across childhood. We found that age was associated with widespread transcriptional remodelling across immune populations, including downregulation of type I and type II interferon response signatures across multiple B cell, monocyte and T cell populations. In contrast, IL-2–STAT5-associated transcriptional programmes increased with age in B- and conventional T cell populations, while cell cycle and proliferation-associated signatures decreased in natural killer cells and effector T cell populations. These changes were accompanied by increasing memory T cell proportions and age-associated reductions in circulating proteins linked to interferon responses (CXCL9, LAMP3, CSF2RB, ITGB7, CD86) and cellular proliferation (TK1 and TYMS). Age was also associated with broader remodelling of cellular regulatory programmes, including post-transcriptional regulation, metabolic processes and immune–tissue interactions, alongside circulating protein changes associated with extracellular matrix regulation (MMP10, MMP12, MMP13). Together, these findings characterise childhood immune maturation as coordinated changes in immune cell composition and functional state, marked by a declining interferon-response signature, shifts in proliferative and cytokine signalling activity, and broader remodelling of immune–tissue regulatory programmes.

## INTRODUCTION

Characterising the healthy immune system across childhood is fundamental to understanding how immune function develops and why susceptibility to disease varies with age (Carter et al., 2024; Mazur et al., 2024; Simon et al., 2015). However, age-associated immune changes in paediatric populations remain relatively poorly defined at cellular and molecular resolution. Immune maturation involves changes in both the abundance and differentiation of immune cell populations and the molecular programmes within individual cells, which may not be captured by changes in cellular composition alone. Furthermore, the extent to which these transcriptional changes are reflected in circulating proteins remains unclear. As developmental trajectories may differ across immune cell populations and circulating mediators of immune responses, an integrated characterisation of immune cell composition, cell type-specific transcriptional programmes and circulating protein profiles is needed to define immune development in children. This knowledge is essential for understanding how age-associated differences in immune function shape susceptibility and protection against disease throughout childhood.

Despite growing efforts to generate immune cell atlases, comprehensive paediatric-specific datasets remain relatively limited, particularly those integrating transcriptomic profiling with broad plasma proteomic analysis in the same individuals (Taylor et al., 2019). Previous studies comparing children and adults have reported stronger interferon-associated and inflammatory responses in children, particularly in the context of respiratory infection and airway immunity (Green et al., 2018; Koch et al., 2022; Loske et al., 2022; Setar and Coates, 2026; Yoshida et al., 2022). However, these comparisons do not establish how such immune programmes evolve within the paediatric period itself. Defining these trajectories is important for distinguishing developmental changes within childhood from differences observed between children and adults.

Here, we used single cell RNA sequencing (scRNA-seq) of peripheral blood mononuclear cells (PBMC) from 60 children aged 1–16 years and plasma proteomic profiling in 56 participants using the Olink Reveal panel (1033 proteins). We aimed to characterise age-associated changes in immune cell composition and transcriptional programmes across major immune lineages, identify shared and cell type specific biological pathways, and assess the extent to which these changes were reflected in circulating protein concentration. This approach provides a comprehensive, multi-dimensional assessment of immune development across childhood and adolescence, highlighting both conserved and divergent molecular trajectories across immune cell populations.

## RESULTS

### 1. Developmental changes in peripheral immune cell populations throughout childhood

Peripheral blood samples were collected from 60 children undergoing general anaesthesia at the Royal Children’s Hospital, Melbourne, Australia. Participants spanned four age groups: infants (1-2 years, *n* = 7), preschool (1–5 years, *n* = 19), childhood (6–10 years, *n* = 21) and adolescence (11–16 years, *n* = 13), with ages ranging from 1.09 to 16.27 years (Figure 1A). The cohort comprised 26 females (43%) and 34 males (57%). Procedures that participants were undergoing included tonsillectomy and/or adenoidectomy (*n* = 54, 90%), bronchoscopy (*n* = 3, 5%) and other airway assessments (*n* = 3, 5%). The most common indications for procedures were investigation of suspected obstructive sleep apnoea (OSA; *n* = 43, 72%), a history of tonsillitis (*n* = 4, 6.7%) and hearing concerns (*n* = 4, 6.7%). Clinical indications for procedures and medical histories obtained from parent questionnaires are summarised in Supplementary Table 1.

**Figure 1.**
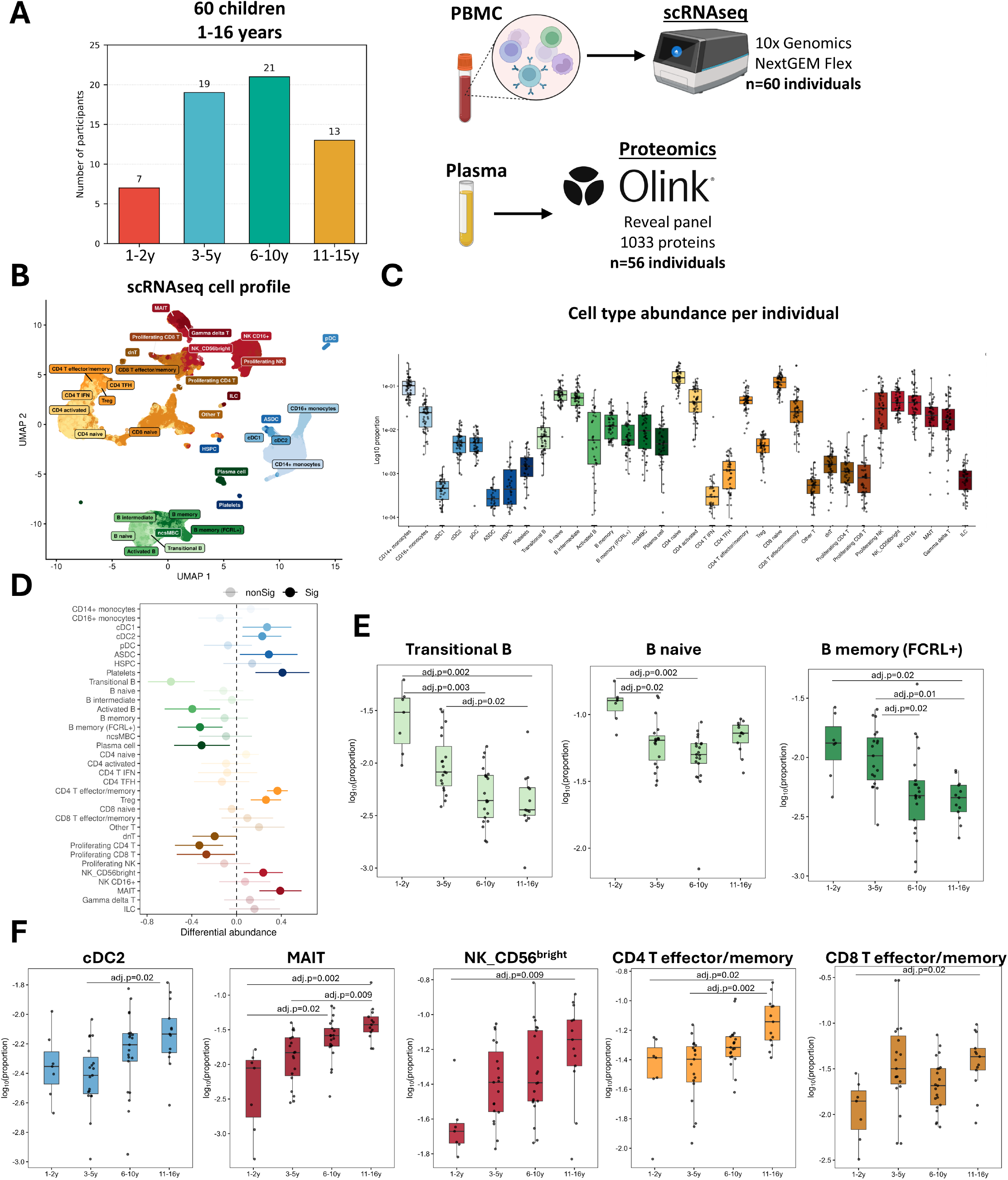
Developmental changes in peripheral immune cell populations throughout childhood. **(A)** Peripheral blood samples were collected from 60 children spanning three age groups: infancy (1-2y, *n*=7), preschool (3–5 years, *n* = 19), childhood (6–10 years, *n* = 21) and adolescence (11–16 years, *n* = 13). PBMCs from all participants underwent single-cell RNA sequencing using the 10x Genomics Chromium Next GEM Flex assay. Plasma samples from 56 participants were profiled using the Olink Reveal panel**. (B)** UMAP visualisation of 34 immune cell populations identified by scRNA-seq. **(C)** Proportions of the 34 immune cell populations in individual participants. **(D)** Forest plot showing age-associated changes in immune cell abundance with age modelled as a continuous variable. Filled circles indicate populations with significant age-associated changes; open circles indicate populations without significant changes. **(E-F)** Age-associated differences in immune cell abundance across four age groups: infancy, preschool, childhood and adolescence, showing populations with significant differences in abundance between age groups.

PBMCs from all participants underwent scRNA-seq using the 10x Genomics Chromium Next GEM Flex assay. Plasma proteomics profiling using the Olink Reveal panel, which measures 1,033 proteins associated with immune responses, was performed on 56 out of 60 children for whom plasma samples were available (Figure 1A). Proteomics data are available in Supplementary Table 2. These complementary approaches provide a multimodal characterisation of immune development throughout childhood and adolescence, analysing transcriptional profiles at single cell resolution and combining that with circulating protein concentration.

scRNA-seq annotation identified 34 cell populations representing expected immune lineages, including monocytes, dendritic cells (DCs), B cells, CD4⁺ T cells, CD8⁺ T cells, natural killer (NK) cells, mucosal-associated invariant T (MAIT) cells, γδ T cells, innate lymphoid cells (ILCs), and small proportions of haematopoietic stem and progenitor cells (HSPCs) (Figure 1B, Supplementary Figure 1). Distribution of identified cell populations across all 60 individuals is shown in Figure 1C.

Differential abundance analysis of the 34 cell populations in the scRNA-seq dataset identified 14 populations with significant age-associated changes when age was modelled as a continuous variable (Figure 1D). Populations that increased with age included conventional dendritic cells (cDC1 and cDC2), AXL⁺ SIGLEC6⁺ dendritic cells (ASDCs), CD4⁺ effector memory T cells, regulatory T cells (Tregs), CD56^bright^ NK cells and MAIT cells. In contrast, activated B cells, FCRL⁺ memory B cells, plasma cells, double-negative T cells (dnT cells) and proliferating CD3⁺ and CD8⁺ T cells decreased in abundance with age (Figure 1D). To further investigate age-related differences between developmental stages, age was categorised into four groups: infancy (1–2 years), preschool (3–5 years), childhood (6–10 years) and adolescence (11–16 years). This analysis revealed widespread reductions in transitional and FCRL⁺ memory B cell abundance across age groups, while naïve B cells initially decreased, followed by a nominal increase during adolescence (Figure 3E). MAIT cell abundance was increased in both the 6–10-year and 11–16-year groups relative to infants, whereas increases in CD56_bright NK cells, CD4⁺ effector memory and CD8⁺ effector memory T cells were restricted to comparisons between infants and adolescents (Figure 3F). Notably, CD8⁺ effector memory T cells, which did not reach significance in the continuous age analysis, showed a significant increase between infancy and adolescence, highlighting how age-group comparisons can reveal developmental differences that may not be captured when age is modelled continuously.

### 2. Developmental variation in circulating proteins and associated immune pathways

Principal component analysis (PCA) of the plasma Olink proteomic dataset revealed a modest association between age and protein expression patterns, with age-related variation captured by principal component 3 (PC3), which accounted for 4.7% of the total variance (Figure 2A). The top proteins contributing to PC3 are shown in Figure 2B. To further characterise age-associated changes in circulating proteins, linear models adjusted for sex were used to assess associations between protein concentration and age as a continuous variable (Figure 2C). This analysis revealed 85 proteins, whose concentrations were associated with age (FDR-adjusted p < 0.05), most of which decreased with increasing age. Gene set enrichment analysis (GSEA) of the proteomic data revealed enrichment of several Hallmark pathways in the downregulated direction. Allograft rejection was the only pathway to reach FDR significance (FDR=0.008), while pathways including interferon-γ response showed nominal enrichment (Figure 2D). To validate the Olink proteomic findings, we analysed publicly available Bio-Plex data from plasma samples collected from the same participants, as previously published by our group (Shanthikumar et al., 2025a). Of the proteins measured across both platforms, 16 were shared. Correlation analysis of the age-associated regression coefficients demonstrated strong concordance between platforms (Pearson r = 0.80, p = 0.0001), providing cross platform support for the observed protein–age relationships (Figure 2E).

**Figure 2.**
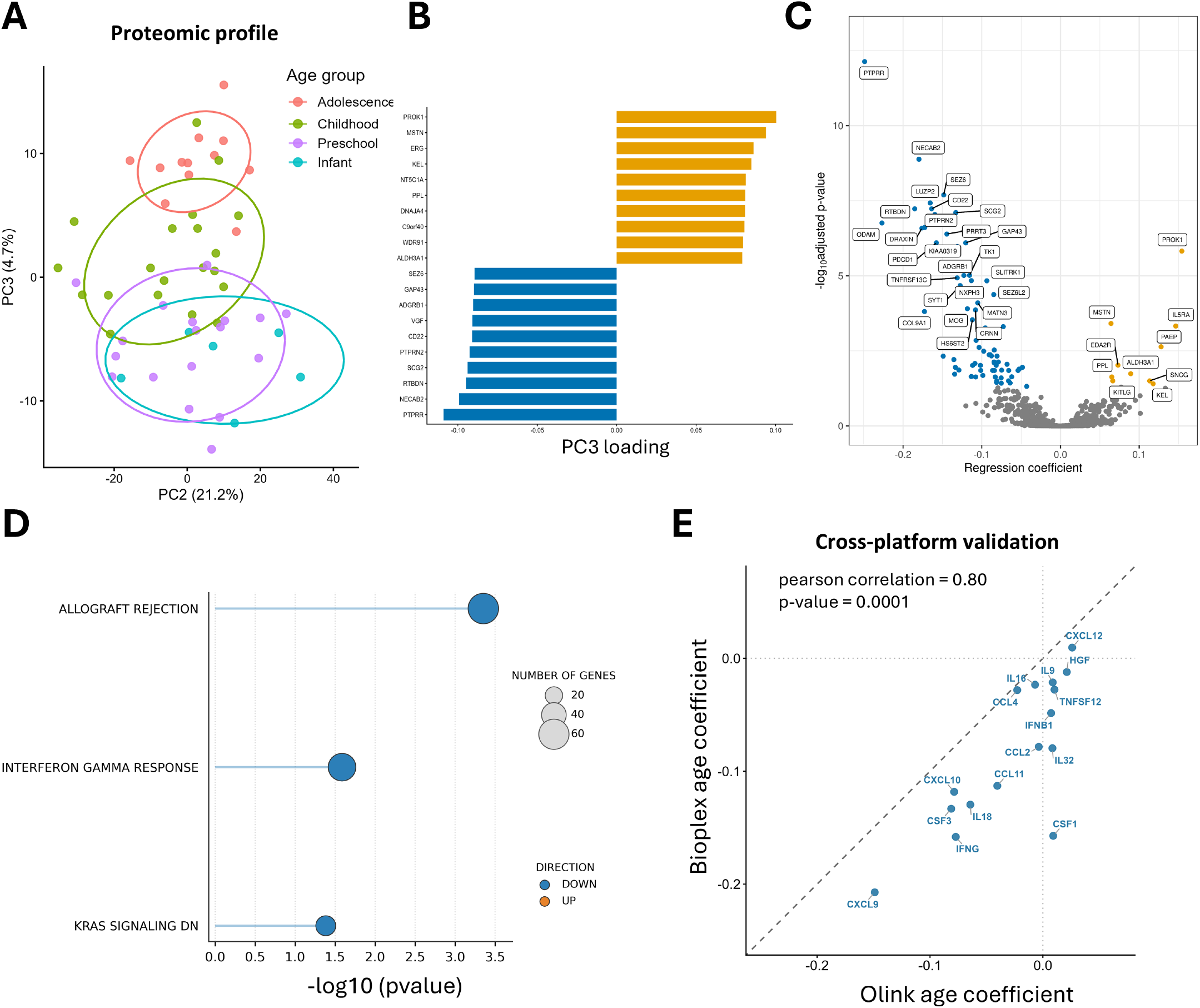
Developmental variation in circulating proteins and associated immune pathways. **(A)** Principal component analysis (PCA) of plasma proteomic profiles, showing age-associated variation captured by PC3. **(B)** Top proteins contributing positively (orange) and negatively (blue) to PC3. **(C)** Volcano plot of age-associated differential protein abundance with FDR-adjusted p < 0.05 considered statistically significant. (**D)** Gene set enrichment analysis (GSEA) of plasma proteomic data, showing pathways enriched with increasing (orange) or decreasing (blue) age. Unadjusted *p* values are displayed, as only the top-ranking pathway remained significant following FDR correction. **(E)** Cross-platform validation of selected Olink protein findings using Bio-Plex measurements from the same participants, demonstrating concordant age-associated patterns across platforms for 16 proteins.

### 3. Widespread attenuation of inflammatory pathways and conserved downregulation of *IGF2BP3* across B cell and monocyte populations with age

Having identified age-associated changes in immune cell composition and circulating protein levels, we next investigated the transcriptional changes underlying immune maturation at the cellular level. Differential expression analysis was restricted to cell populations with sufficient cell numbers to support robust detection of differentially expressed genes (DEGs). Age-associated upregulation and downregulation of DEGs was observed across multiple cell types, with distinct cell type-specific patterns of transcriptional change (Figure 3A). Based on these findings, we focused subsequent transcriptional analyses on 11 cell populations: two monocyte populations, two B cell populations, three innate and unconventional lymphocyte populations (NK, gamma delta T and MAIT cells), and naïve and effector/memory populations of both CD4 and CD8 T cells.

**Figure 3.**
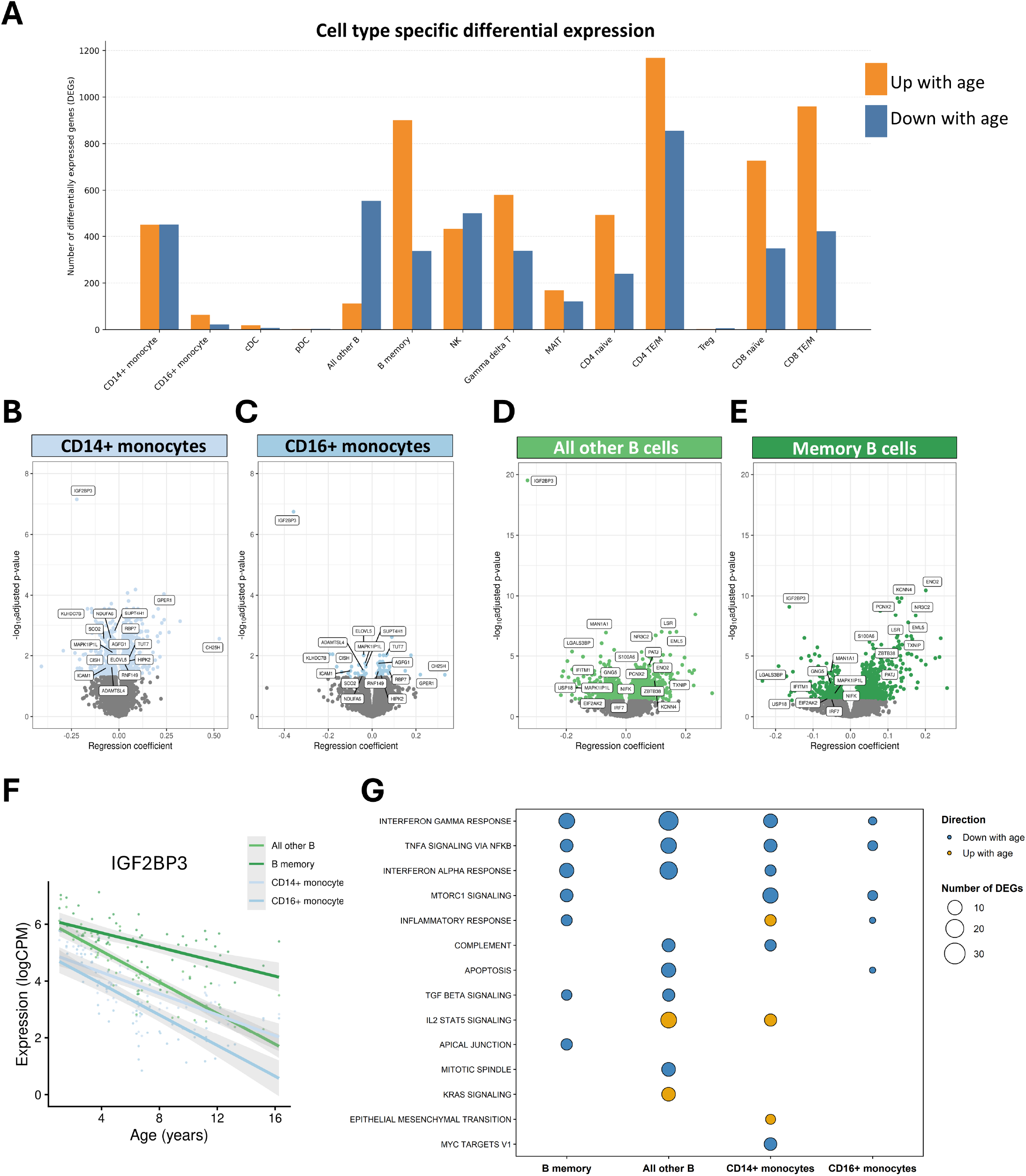
Widespread attenuation of inflammatory pathways and conserved downregulation of *IGF2BP3* across B cell and myeloid populations with age. **(A)** Bar plot showing the number of differentially expressed genes (DEGs) associated with age in each cell type, with genes upregulated with age shown in orange and genes downregulated with age shown in blue. **(B-E)** Volcano plots showing age-associated differentially expressed genes (DEGs) in **(B)** CD14⁺ monocytes and **(C)** CD16⁺ monocytes, with DEGs shared between the two populations highlighted. **(D-E)** Volcano plots showing age-associated DEGs in **(D)** other B cells and **(E)** memory B cells, with shared DEGs highlighted. **(F)** *IGF2BP3* expression over age across CD14⁺ monocytes, CD16⁺ monocytes, other B cells and memory B cells. **(G)** Over representation analysis (ORA) of DEGs across the four populations. Blue indicates pathways enriched among downregulated genes, orange indicates pathways enriched among upregulated genes, and dot size represents the number of DEGs in each pathway. Differential gene expression was assessed using pseudobulk analysis, with FDR-adjusted p < 0.05 considered statistically significant.

Pseudobulk differential gene expression analysis of CD14⁺ classical and CD16⁺ non-classical monocytes identified a range of age-associated transcriptional changes, with 901 differentially expressed genes (DEGs) identified in CD14^+^ monocytes, 85 DEGs in CD16^+^ monocytes, and 17 DEGs shared between the two populations (Figure 3B-C). Among these, *CH25H*, which encodes cholesterol 25-hydroxylase and contributes to the regulation of innate immune responses and cholesterol metabolism (Takahashi et al., 2021) was upregulated with age in both monocyte populations. *ICAM1*, encoding intercellular adhesion molecule 1 (ICAM-1/CD54), an adhesion glycoprotein involved in leukocyte recruitment and migration into tissues (Singh et al., 2021), was downregulated with age in both populations.

To assess age-associated transcriptional changes across B cell subsets, differential gene expression analysis was performed on two broader populations: memory B cells (1238 DEGs identified), comprising conventional memory and FCRL⁺ memory B cells, and other B cells (664 DEGs identified), comprising intermediate, naïve and transitional B cells. This grouping enabled a more robust assessment of age-associated transcriptional changes across these populations. Twenty DEGs were shared between the two populations (Figure 3D-E). Among these, *TXNIP*, a regulator of cellular redox balance with reported roles in B cell regulation (Bradford et al., 2024) was upregulated with age in both populations. Conversely, *IFITM1* and *IRF7*, genes associated with interferon responses (Schneider et al., 2014), were downregulated with age in both populations.

*IGF2BP3*, which encodes an RNA-binding protein involved in regulating mRNA stability and translation, was consistently downregulated with age across all B cell and monocyte populations examined (memory B cells: FDR = 8.1E^-10^; other B cells: FDR = 3.0E-^20^, CD14⁺ monocytes: FDR = 2.4E^-08^, CD16⁺ monocytes: FDR = 1.8E^-07^; Figure 3F). This pattern suggests a conserved age-associated change in post-transcriptional regulatory programmes across these lineages.

We next performed over representation analysis (ORA) of age-associated DEGs in CD14⁺ monocytes, CD16⁺ monocytes, memory B cells and other B cells to identify biological pathways shared across, or uniquely enriched within, these four populations. Figure 3G shows significantly enriched MSigDB Hallmark gene sets across the four populations, and Supplementary Tables 3-4 provide the complete lists of DEGs and enriched pathways identified using the MSigDB Hallmark database. This analysis revealed consistent downregulation of interferon-γ response and TNFα signalling across all four populations, as well as downregulation of the interferon-α response across three populations (all excluding CD16+ monocytes). In contrast, relatively few pathways were enriched among age-associated upregulated genes, with IL-2/STAT5 signalling representing the only pathway enriched in more than one population, specifically other B cells and CD16⁺ non-classical monocytes. The inflammatory response gene set showed opposing patterns between memory B cells, where it was downregulated, and CD14⁺ monocytes, where it was upregulated.

### 4. Age-associated changes in innate-like and unconventional lymphocytes reveal reduced cell-cycle and DNA repair signatures in NK cells

Pseudobulk differential gene expression analysis of innate-like and unconventional lymphocyte populations identified a range of age-associated transcriptional changes (NK cells: 931 DEGs, MAIT cells: 288 DEGs, and γδ T cells: 916 DEGs), including 51 DEGs shared across all three populations, with selected top-ranked genes highlighted in Figure 4A–C. Consistent with the findings in B cells, *TXNIP* was upregulated with age across all three populations. Conversely, *FASLG*, which encodes Fas ligand (FasL), a member of the TNF superfamily that binds the FAS receptor (CD95) to induce apoptosis (Dockrell, 2003), was downregulated with age. This finding is consistent with previous observations of reduced *FASL* mRNA expression in resting peripheral blood lymphocytes from centenarians compared to younger adults (Pinti et al., 2004).

**Figure 4.**
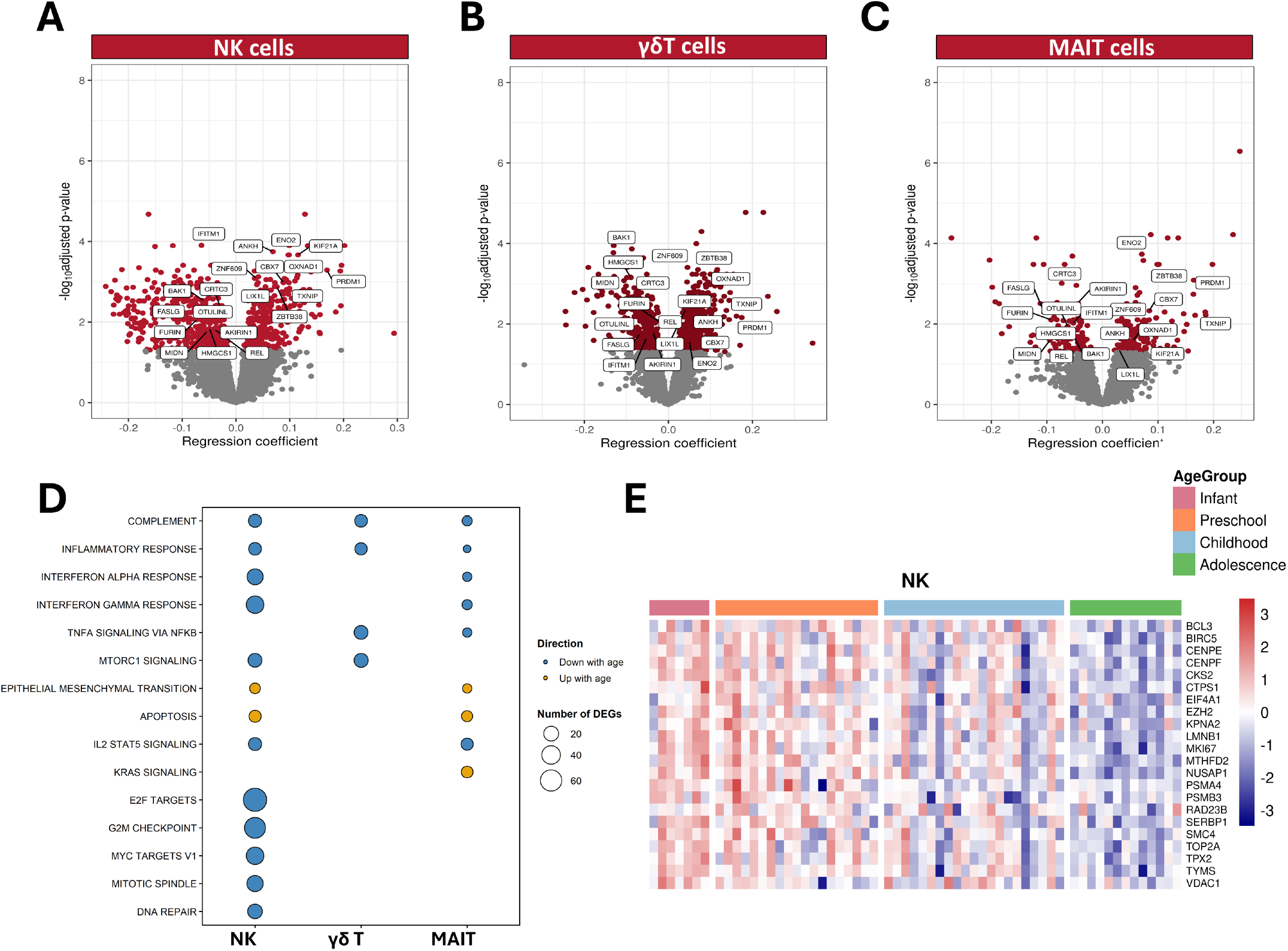
Age-associated changes in innate-like and unconventional lymphocytes reveal reduced cell-cycle and DNA repair signatures in NK cells. **(A-C)** Volcano plots showing age-associated differentially expressed genes (DEGs) in **(A)** NK cells, **(B)** γδ T cells and **(C)** MAIT cells, with shared DEGs highlighted. **(D)** Over-representation analysis (ORA) of DEGs across the three populations. Blue indicates pathways enriched among downregulated genes, orange indicates pathways enriched among upregulated genes, and dot size represents the number of DEGs in each pathway. **(E)** Heatmap showing expression of DEGs associated with proliferative pathways in NK cells across individual participants, ordered by age. Differential gene expression was assessed using pseudobulk analysis, with FDR-adjusted p < 0.05 considered statistically significant.

ORA of age-associated DEGs revealed shared downregulation of complement and inflammatory response pathways across the three populations. Interferon-α, interferon-γ and IL-2/STAT5 signalling were also downregulated in NK and MAIT cells, but not γδ T cells, which instead showed unique downregulation of TNF signalling and mTORC1 signalling (Figure 4D, with full DEG and pathway list provided in Supplementary Tables 3-4). In contrast, epithelial–mesenchymal transition and apoptosis gene sets were enriched among upregulated genes in NK and MAIT cells. The enrichment of apoptosis-associated pathways among upregulated genes in NK and MAIT cells, despite the concurrent downregulation of *FASLG*, may suggest that age-associated changes in cell death regulation involve broader transcriptional responses rather than a uniform shift in apoptotic activity.

NK cells exhibited a distinct pattern of age-associated transcriptional changes, with enrichment of multiple pathways related to cell-cycle regulation and proliferation, including E2F targets, G2M checkpoint, MYC targets V1, mitotic spindle and DNA repair. Selected genes contributing to these pathways are shown in Figure 4E, with expression patterns across individual participants ordered by age.

### 5. Opposing age-related trajectories in interferon and IL-2/STAT5 signalling across conventional T cell populations

Pseudobulk differential gene expression analysis of conventional T cell populations identified a range of age-associated transcriptional changes (CD4⁺ naïve;731 DEGs, CD4⁺ effector memory (TEM); 2023 DEGs, CD8⁺ naïve; 1075 DEGs, and CD8⁺ TEM; 1382 DEGs), including 20 DEGs shared across all four populations (Figure 5A–D). Among these, *TNFSF8* and *STAT4* increased with age, whereas several interferon-associated genes, including *IFITM1*, *IRF7* and *ISG15*, decreased with age. These transcriptional changes were reflected at the pathway level, with ORA revealing broad downregulation of IFN-α and IFN-γ response pathways alongside enrichment of IL-2/STAT5 signalling among age-associated upregulated genes in multiple cell populations (Figure 5E, with full DEG and over-represented pathway list provided in Supplementary Tables 3-4). Additionally, CD4⁺ and CD8⁺ TEM cells showed age-associated changes resembling those observed in NK cells, with downregulation of cell-cycle and proliferation-associated pathways, including E2F targets, MYC targets V1, mitotic spindle and G2M checkpoint (Figure 5F-G). The shared attenuation of these pathways across innate and adaptive effector lymphocytes suggests an age-associated reduction in proliferative and cell-cycle programmes, potentially reflecting a transition from a more immature immune state towards a more differentiated immune phenotype during later childhood and adolescence. This is further supported by the declining abundance of proliferating CD4⁺ and CD8⁺ T cell subsets across childhood, evident both when age was modelled continuously (Figure 1D) and when stratified into preschool (1–5 years), childhood (6–10 years) and adolescence (11–16 years) age groups (Figure 5H), consistent with an age-associated reduction of proliferative capacity.

**Figure 5.**
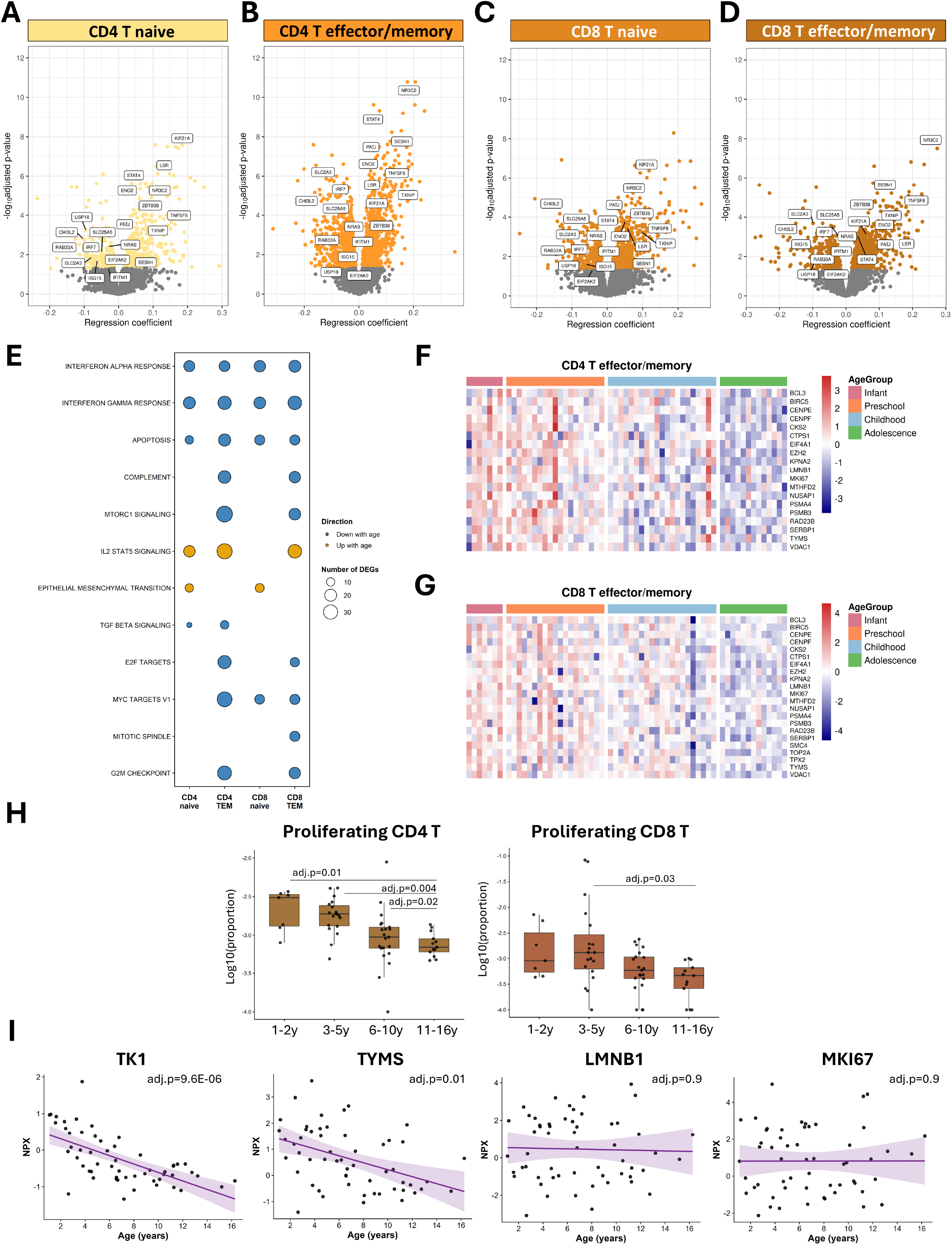
Opposing age-related trajectories in interferon and IL-2/STAT5 signalling across conventional T cell populations. **(A-D)** Volcano plots showing age-associated differentially expressed genes (DEGs) in **(A)** CD4⁺ naïve T cells, **(B)** CD4⁺ effector/memory T cells, **(C)** CD8⁺ naïve T cells and **(D)** CD8⁺ effector/memory T cells, with shared DEGs highlighted. **(E)** Over-representation analysis (ORA) of DEGs across the four populations. Blue indicates pathways enriched among downregulated genes, orange indicates pathways enriched among upregulated genes, and dot size represents the number of DEGs in each pathway. **(F-G)** Heatmaps showing expression of DEGs associated with proliferative pathways in **(F)** CD4⁺ and **(G)** CD8⁺ effector/memory T cells across individual participants, ordered by age. **(H)** Age-associated changes in proliferating CD4 and CD8 T cell population abundance per age grouping **(I)** Age-associated changes in plasma protein levels of TK1, TYMS, LMNB1 and MKI67 measured using Olink proteomics. For all statistical analysis, FDR-adjusted p < 0.05 was considered statistically significant.

To assess whether these transcriptional and abundance changes were reflected at the protein level, we analysed circulating proteins corresponding to cell-cycle and proliferation-associated genes represented in the Olink Reveal panel (Supplementary Table 2). TK1 (FDR = 9.6E^-06^) and TYMS (FDR =0.01) showed significant age-associated decreases (Figure 5I), consistent with the transcriptomic findings. In contrast, LMNB1 and MKI67 did not change significantly with age, suggesting that the correspondence between age-associated transcriptional changes and circulating protein abundance was selective rather than uniform.

### 6. Cross-omic analysis reveals widespread downregulation of interferon responses with age

As highlighted by the cell type-specific ORA, genes downregulated with age were significantly enriched for both IFN-α and IFN-γ response signatures across all cell types. Figure 6A highlights key differentially expressed genes contributing to these enrichments across multiple cell types. The substantial overlap between the two gene sets highlights the interconnected nature of type I and type II interferon responses, suggesting that these signatures should not be interpreted as entirely distinct pathways, but rather as overlapping transcriptional programmes that may share common age-associated regulation. For example, *IRF7* was shared between both gene sets, whereas *IFITM1* was specific to IFN-α and *CD38* to IFN-γ. Across these genes, we observed a widespread age-associated downregulation across 7–9 immune cell populations, depending on the gene (Figure 6B).

**Figure 6.**
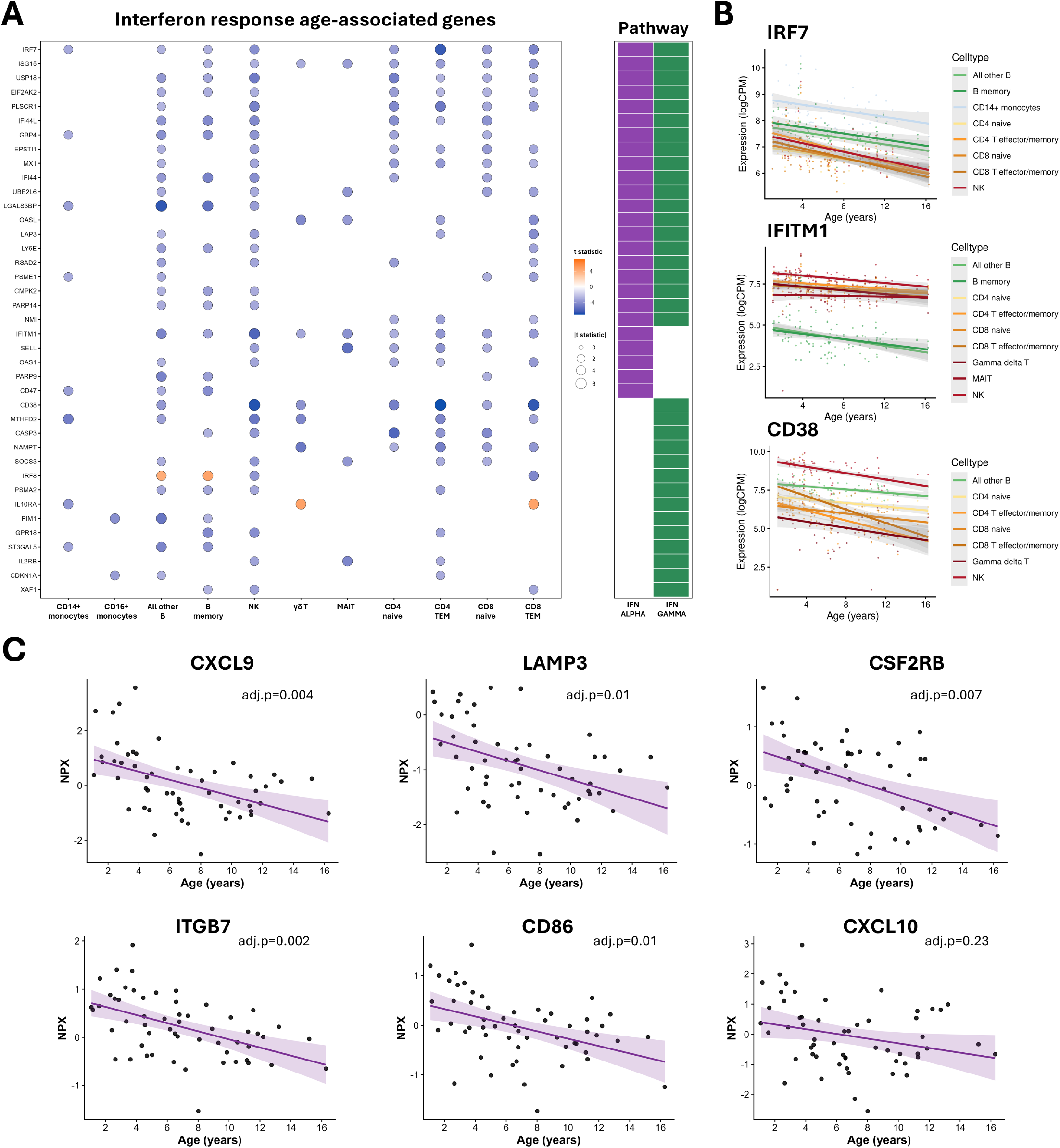
Cross-omic analysis reveals widespread downregulation of interferon responses with age. **(A)** Summary of age-associated differentially expressed genes (DEGs) across cell types belonging to the IFN-α and IFN-γ response gene sets, identified by over-representation analysis (ORA). Dot size represents the age-association t-statistic, and colour indicates direction of change (blue, downregulated with age; orange, upregulated with age). Selected genes are shown, including those shared between both gene sets and those specific to either pathway. **(B)** Examples of genes downregulated with age across seven or more cell types: *IRF7* (shared by both gene sets), *IFITM1* (IFN-α-specific) and *CD38* (IFN-γ-specific). Differential gene expression was assessed using pseudobulk analysis, with FDR-adjusted p < 0.05 considered statistically significant. **(C)** Examples of proteins measured by Olink that belong to these pathways, with FDR-adjusted p < 0.05 considered statistically significant.

We next examined the corresponding protein level patterns using Olink Reveal. Of the 56 proteins present in the Reveal panel that belonged to either or both Hallmark interferon response gene sets, five were significantly decreased in concentration with age: CXCL9 (FDR = 0.004), LAMP3 (FDR = 0.01), CSF2RB (FDR = 0.007), ITGB7 (FDR = 0.0022) and CD86 (FDR = 0.01) (Figure 6C). CXCL10 was also associated with age before correction for multiple testing but did not remain significant following FDR correction (Figure 6C).

### 7. Divergent IL-2/STAT5 signalling programmes across lymphocyte populations

Cell type-specific ORA revealed contrasting age-associated patterns in IL-2 STAT5 signalling, with enrichment among genes upregulated with age in B- and T-cell subsets, but among genes downregulated with age in NK and MAIT cells. These findings suggest that age-associated changes in IL-2 STAT5-related transcriptional programmes differ across lymphocyte populations. Differentially expressed genes contributing to these enrichments across cell types were organised into six overarching patterns: (1) upregulated with age across multiple cell types; (2) upregulated with age uniquely in B cells; (3) upregulated with age uniquely in monocytes; (4) downregulated with age across multiple cell types; (5) downregulated with age specifically in NK, γδ T and MAIT cells; and (6) mixed directions of change across cell types (Figure 7A). For instance, *AHNAK* and *RABGAP1L*, were upregulated with age across multiple lineages; *COCH*, was upregulated specifically in B cells; *SLC2A3* and *IL2RB* were downregulated with age across multiple cell types; and *IL10RA* showed mixed direction of change across cell types (Figure 7B-D).

**Figure 7.**
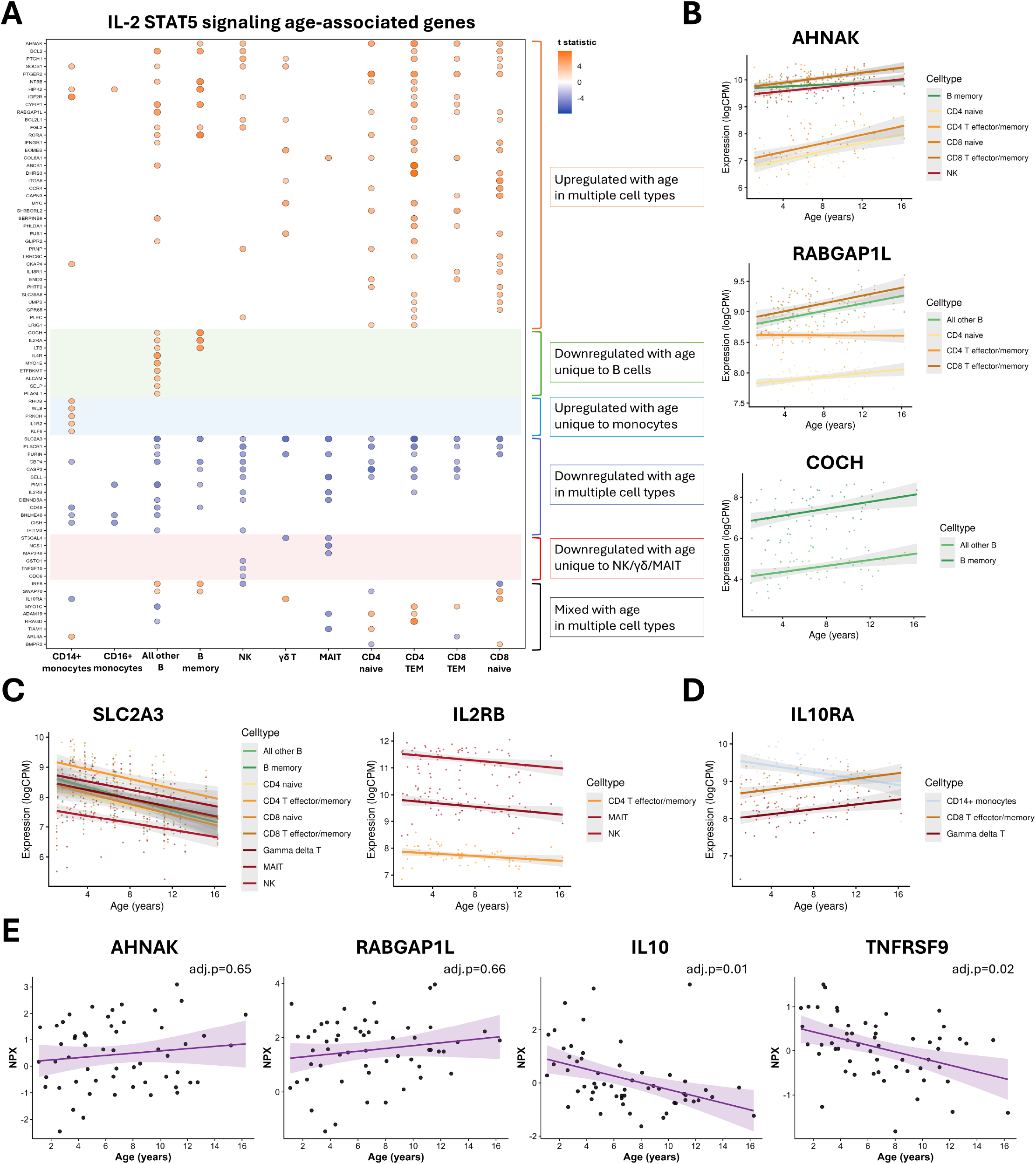
Divergent IL-2/STAT5 signalling programmes across lymphocyte populations. **(A)** Summary of age-associated differentially expressed genes (DEGs) across cell types belonging to the IL-2/STAT5 signalling gene set, identified by over-representation analysis (ORA). Dot size represents the age-association *t*-statistic, and colour indicates direction of change (blue, downregulated with age; orange, upregulated with age). Selected genes illustrate consistent, cell type-specific and mixed direction of age-associated expression. **(B)** Examples of genes upregulated with age across multiple cell types (*AHNAK* and *RABGAP1L*) and *COCH*, which increased specifically in B cells. **(C)** Examples of genes downregulated with age across multiple cell types (*SLC2A3* and *IL2RB*). **(D)** *IL10RA*, demonstrating mixed directions of age-associated expression across cell types. Differential gene expression was assessed using pseudobulk analysis, with FDR-adjusted p < 0.05 considered statistically significant. **(E)** Examples of proteins measured by Olink belonging to this pathway, with FDR-adjusted p < 0.05 considered statistically significant.

We next examined corresponding protein level patterns using Olink Reveal. Of the 39 proteins represented on the Reveal panel that belonged to the IL-2 STAT5 signalling gene set, only IL-10 and TNFRSF9 was significantly associated with age after multiple-testing correction (FDR = 0.04=1 and FDR = 0.02, respectively; Figure 7E). *AHNAK* and *RABGAP1L* also illustrate directional concordance, although neither protein level association reached statistical significance (Figure 7E).

### 8. Developmental changes in extracellular matrix regulation and tissue homeostasis

Beyond age-associated changes in immune activation and differentiation, we identified coordinated changes in transcriptional programmes associated with extracellular matrix (ECM) regulation and TGF-β signalling. Epithelial–mesenchymal transition (EMT) pathways were enriched among genes upregulated with age in monocytes, NK cells, MAIT cells, and naïve CD4 and CD8 T cells, whereas TGF-β signalling was reduced in both B cell populations and CD4 T cell subsets (Figure 8A). Representative genes illustrating these changes are shown in Figure 8B-C, including increased expression of *TIMP1*, *ITGB1* and *FN1* associated with EMT (Figure 8B), and decreased expression of *PPM1A*, *TGFBR1* and *SMAD1* associated with TGF-β signalling (Figure 8C). Consistent with these transcriptional changes, circulating protein levels of the ECM-remodelling metalloproteinases MMP10 (FDR=0.0008), MMP12 (FDR=0.0003) and MMP13 (FDR=0.03) as well as the ECM associated SCG2, also decreased with age (Figure 8D). Together, these findings suggest that childhood immune maturation is accompanied by age-associated changes in systemic pathways involved in ECM regulation and tissue homeostasis.

**Figure 8.**
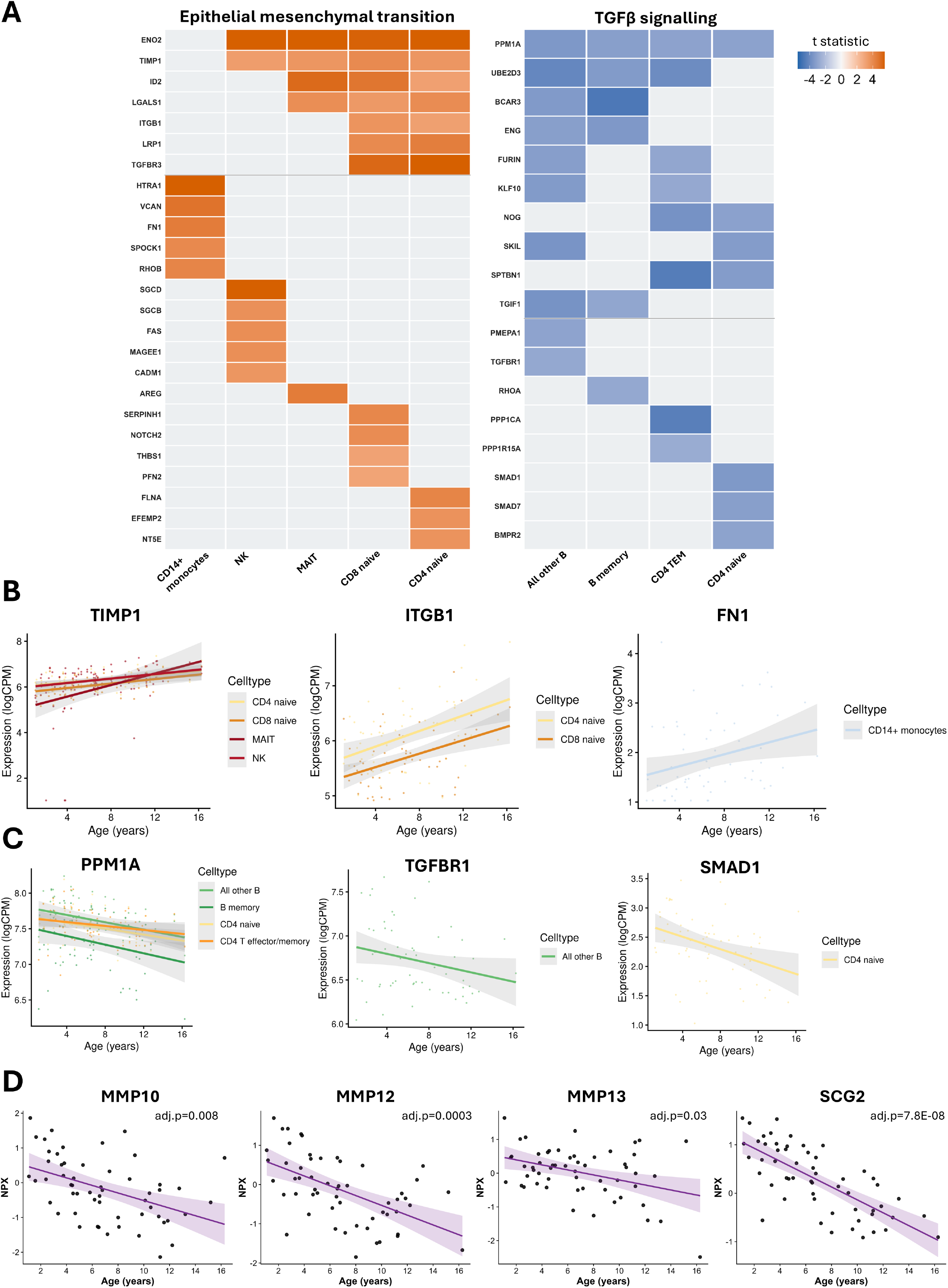
Developmental changes in extracellular matrix regulation and tissue homeostasis. **(A)** Over-representation analysis (ORA) of age-associated differentially expressed genes, showing enrichment of epithelial–mesenchymal transition (EMT) and TGF-β signalling pathways across immune cell populations**. (B–C)** Expression of representative genes associated with EMT (*TIMP1*, *ITGB1* and *FN1*) and TGF-β signalling (*PPM1A*, *TGFBR1* and *SMAD1*) **(D)** Age-associated changes in plasma protein levels of extracellular matrix-remodelling metalloproteinases measured using Olink proteomics. For all statistical analysis, FDR-adjusted p < 0.05 was considered statistically significant.

### 9. Consistent upregulation of metabolic and redox regulatory genes across immune cell populations

*TXNIP* and *ENO2*, two genes implicated in cellular metabolism and redox regulation, were consistently upregulated with age across nine immune cell populations: memory B cells, other B cells, NK cells, MAIT cells, γδ T cells, CD4 naïve T cells, CD4 effector/memory T cells, CD8 naïve T cells and CD8 effector/memory T cells (Supplementary Figure 2). As these genes encode intracellular proteins that were not measured by the Olink Reveal panel, corresponding age-associated changes at the protein level could not be assessed. Functionally, these findings may reflect age-associated remodelling of cellular metabolic regulation and redox homeostasis across diverse immune lineages.

## DISCUSSION

Using single cell transcriptomic and plasma proteomic profiling in 60 children aged 1–16 years, we characterised age-associated changes in immune development. We identified widespread downregulation of type I and type II interferon response signatures, alongside increasing IL-2–STAT5-associated transcriptional programmes in B and T cells and reduced proliferation-associated signatures in NK and effector lymphocyte populations. These changes were accompanied by increasing memory and unconventional T cell proportions and age-associated reductions in circulating proteins linked to interferon responses and cellular proliferation. Beyond inflammatory and differentiation programmes, we identified broader age-associated changes in cellular regulation, including reduced *IGF2BP3* expression and increased *TXNIP* and *ENO2*, suggesting remodelling of post-transcriptional metabolic and redox-associated programmes. We also identified age-associated changes in EMT-related pathways and TGF-β signalling across multiple immune cell populations, alongside declining circulating matrix metalloproteinase concentrations, highlighting developmental changes in pathways involved in extracellular matrix regulation and tissue homeostasis.

We observed downregulation of type I and type II interferon response signatures across many immune cell populations with increasing age. Previous studies have reported heightened interferon-associated responses in children compared with adults, particularly in the context of airway immunity to SARS-CoV-2, with increased baseline antiviral activity proposed as one contributor to the relative protection of children against severe COVID-19 (Loske et al., 2022; Yoshida et al., 2022). More broadly, a systematic analysis of 32 infectious diseases (bacterial and viral) found that school-age children generally experienced the lowest disease severity, with severity increasing during adulthood for many infections (Glynn and Moss, 2020). Our findings extend this work by demonstrating age-associated reductions in interferon-related transcriptional programmes within a paediatric cohort spanning 1–16 years, suggesting that these pathways continue to evolve throughout childhood and adolescence. The shared downregulation of interferon-associated genes across B cells, monocytes and multiple T cell populations further indicates that this pattern is not restricted to a single lineage. Consistent with aspects of these transcriptional changes, circulating CXCL9, LAMP3, CSF2RB and ITGB7 also decreased with age. Previous studies of healthy individuals have likewise reported similar age-dependent changes in circulating inflammatory cytokines (Kleiner et al., 2013; Shanthikumar et al., 2025a).

Importantly, the reduction in interferon-associated signatures did not occur in isolation. We also observed concurrent increased expression of genes associated with IL-2 STAT5 signalling with age in B and T cell populations, alongside reduced cell-cycle and proliferation-associated programmes in NK cells and CD4 and CD8 effector/memory T cells. The reductions in circulating TK1 and TYMS provide additional protein level evidence consistent with changes in proliferation associated programmes. In addition to transcriptional remodelling, we also observed age-associated changes in immune cell composition, including an increase in memory T cell populations, as has been observed previously in whole blood flow cytometry profiling of the same cohort (Shanthikumar et al., 2025b). Together, these findings suggest that immune development involves a shift in the balance of transcriptional programmes, from stronger baseline antiviral and inflammatory signatures in younger children towards increasingly differentiated lymphocyte states with age.

Several studies have used scRNA-seq profiling to characterise age-related changes in peripheral immune populations, although differences in cohort composition, age distribution and analytical approaches make direct comparisons challenging. Nehar-Belaid et al. (2026) integrated scRNA-seq datasets spanning childhood, adulthood, and older age and reported increasing memory T cell proportions with age, consistent with our findings (Nehar-Belaid et al., 2026). While this study provided extensive characterisation of immune cell composition, comparisons of age-associated gene expression across integrated datasets are complicated by differences in experimental protocols, sequencing depth and batch effects. Nevertheless, their supplementary analyses also suggested declining interferon-associated transcriptional signatures across the lifespan. Similarly, Wang et al. (2025) profiled peripheral immune cells from 220 healthy individuals aged 0 to over 90 years and identified T cells as the population most extensively affected by age, with substantially fewer changes identified across B cell and myeloid populations (Wang et al., 2025). A larger integrated PBMC atlas comprising approximately 9 million cells from 2,600 donors across 15 studies reported similar patterns although paediatric representation was limited to approximately 80 children, more than half of whom had COVID-19 (Cujba et al., 2026). Collectively, these studies support substantial remodelling of peripheral immune composition and transcriptional states across the lifespan. Our study specifically focused on childhood, providing an opportunity to characterise developmental changes within this narrower age window. Notably, we identified transcriptional changes across B cell, T cell, NK cell and myeloid populations, suggesting that immune maturation during childhood extends beyond the predominantly T cell associated changes highlighted in previous lifespan studies.

Beyond changes in immune cell composition and inflammatory activity, our findings suggest that childhood immune maturation involves broader remodelling of cellular regulatory programmes, encompassing post-transcriptional regulation, metabolic processes and immune–tissue interactions. The consistent age-associated reduction in *IGF2BP3* across B cell and monocyte populations suggests developmental changes in post-transcriptional regulation. *IGF2BP3* encodes an RNA-binding protein involved in regulating mRNA stability and translation, and its higher expression in paediatric compared with adult bone marrow B cell precursors has previously been reported (Jensen et al., 2013). In parallel, *TXNIP* and *ENO2* were consistently upregulated with age across nine immune cell populations, suggesting broader changes in cellular metabolic and redox regulation. *TXNIP* regulates glucose metabolism and interacts with the thioredoxin system, which contributes to cellular redox control, while *ENO2* encodes a glycolytic enzyme (Muri and Kopf, 2023; Ni et al., 2023). We also identified coordinated changes in transcriptional programmes associated with ECM regulation and TGF-β signalling, suggesting circulating immune cells participate in processes regulating tissue repair, remodelling and homeostasis. These transcriptional changes were accompanied by declining circulating concentrations of MMP10, MMP12 and MMP13, which contribute to ECM turnover and tissue remodelling. Their coordinated reduction may reflect developmental changes in tissue growth and remodelling requirements across childhood. This contrasts with some adult ageing contexts, in which dysregulated MMP activity has been associated with excessive ECM degradation and altered tissue architecture (de Almeida et al., 2022; Freitas-Rodríguez et al., 2017). This broader perspective highlights how the developing systemic immune system undergoes changes not only in its cellular composition and inflammatory responses, but also in the molecular programmes that underpin cellular function and influence interactions with tissue environments.

Despite the identification of multiple age-associated proteins, age explained only approximately 5% of the total variation captured in the plasma proteomic dataset. This suggests that age represents one of several contributors to circulating protein variability, alongside potential biological and environmental differences between individuals. A recent longitudinal study of 100 individuals followed from childhood into early adulthood identified age-associated changes in 54% of plasma proteins using the broader Olink Explore HT panel (5400 proteins), with both increasing and decreasing trajectories and the greatest number of changes occurring between 8 and 16 years of age (Bergström et al., 2026). Age-associated protein clusters were enriched for diverse biological processes, including protein modification, membrane organisation, anatomical structure and cellular respiration, highlighting the broad developmental changes captured by proteome-wide profiling. In contrast, our study used the more targeted Olink Reveal panel to investigate immune-associated proteins in a younger cohort (median age 6.5 years; most participants aged 1–11 years), alongside single cell transcriptional profiling. The younger age distribution of our cohort may provide insight into earlier developmental changes preceding adolescence, a possibility that warrants investigation through larger longitudinal studies spanning childhood and adolescence.

Several limitations of our work should be acknowledged. First, the cross-sectional design limits our ability to infer longitudinal changes in immune development or establish causality. Second, samples were collected during clinically indicated procedures under general anaesthesia, with over 70% of participants undergoing investigation for suspected obstructive sleep apnoea (OSA). Although all children were clinically well at sampling, the potential influence of underlying OSA on peripheral blood immune profiles remains unclear. A recent review reported conflicting evidence regarding immune alterations in paediatric and adult OSA, with studies describing both inflammatory changes and normal immune responses (Ludwig et al., 2022). In a flow cytometry-based study of the same cohort, we observed no differences in immune cell proportions in local or distal tissues between children with confirmed OSA and those with symptoms alone (Shanthikumar et al., 2025b), suggesting that any effects may be limited. Some participants had a history of common childhood allergic and respiratory conditions, including general allergies, asthma, allergic rhinitis and eczema, based on parent-reported surveys. The prevalence of general allergies and eczema was comparable to that reported in Australian population-based studies (Peters et al., 2024; Zeleke et al., 2023). Although asthma and allergic rhinitis were more prevalent in our cohort than expected based on these studies, the proportion of children receiving current treatment for these conditions was consistent with Australian population data (Peters et al., 2024), suggesting that some cases reflected a history of disease rather than active disease at the time of sampling. Nevertheless, the presence of these conditions may limit the generalisability of our findings. Finally, the targeted coverage of the Olink Reveal panel may have limited our ability to detect subtle age-associated effects and comprehensively characterise the circulating proteome.

Together, these findings demonstrate that immune development across childhood involves distinct, lineage-specific changes in immune cell state, cellular composition and circulating protein profiles. They underscore the importance of including paediatric populations in immunological research to better understand age-dependent immune function and disease susceptibility and provide a foundation for understanding how deviations from typical immune development may contribute to immune-mediated childhood disease.

## MATERIALS & METHODS

### Study participants

Peripheral blood samples were collected from 60 children undergoing general anaesthesia at the Royal Children’s Hospital, Melbourne, Australia. Participants spanned three age groups: preschool (1–5 years, *n* = 26), childhood (6–10 years, *n* = 21) and adolescence (11–16 years, *n*= 13), with ages ranging from 1.09 to 16.27 years. The cohort comprised 26 females (43%) and 34 males (57%). Procedures that participants were undergoing included tonsillectomy and/or adenoidectomy (*n* = 54, 90%), bronchoscopy (*n* = 3, 5%) and other airway assessments (*n* = 3, 5%). The most common indications for procedures were investigation of suspected obstructive sleep apnoea (OSA; *n* = 43, 72%), a history of tonsillitis (*n* = 4, 6.7%) and hearing concerns (*n* = 4, 6.7%). Clinical indications for procedures and medical histories obtained from parent questionnaires are summarised in Supplementary Table 1.

### Collection and processing of samples

Samples were collected at the time of clinically indicated procedures (tonsillectomy and/or adenoidectomy). PBMCs were processed from blood samples as described previously (Neeland et al., 2020). Briefly, venous blood was collected in EDTA tubes at the time of the procedure and transferred to the laboratory at room temperature immediately on collection. Plasma was removed by centrifugation at 700 × *g* for 7 min at room temperature and the supernatant (plasma) stored at −80 °C. A 1:1 ratio of RPMI media containing 2% heat-inactivated fetal calf serum (FCS) was added to cells before layering onto 2.0 mL of Ficoll-Paque solution and brake-free centrifugation at 400 × *g* for 30 minutes. Mononuclear cells at the interface of media and Ficoll-Paque solution were aspirated and washed twice in RPMI media by centrifugation at 400 × *g* for 5 min. PBMCs were cryopreserved in liquid nitrogen at 10 × 10^6^/mL in RPMI with 7.5% dimethyl sulfoxide in FCS.

### Single-cell RNA sequencing and data analysis

2×10^6 thawed PBMCs per participant were allocated for scRNA sequencing using the 10x Genomics Single Cell Gene Expression Flex platform (10x Genomics, Pleasanton, California, USA). All steps were processed according to 10x Genomics protocols without modifications. The 60 samples were multiplexed in 4 pools, each pool containing 15 samples. Details related to the samples included in each pool are provided in Supplementary Table 5. Each pool was loaded onto the 10X Genomics chip in one lane, targeting 128,000 cells per lane (8,000 cells per sample). Libraries were sequenced to achieve 20,000 reads per cell on an Illumina NovaSeq 6000. Sequenced reads were processed using the 10x Genomics Cell Ranger (Zheng et al., 2017) v8.0.0 multi pipeline. Reads were aligned to the GRCh38 human reference transcriptome with the Chromium Human Transcriptome Probe Set v1.0.1. Quality control and normalisation by deconvolution (Lun et al., 2016a) were performed on each batch separately with R/Bioconductor packages scuttle (McCarthy et al., 2017) (version 1.4.0) and scran(Lun et al., 2016b) (version 1.22.1), respectively. Low-quality cells were identified based on library size, number of detected genes, and mitochondrial transcript proportion. Doublet-enriched clusters were detected using scDblFinder (Germain et al., 2021) (version 1.8.0) were further filtered from each batch. Batch correction was performed using the fastMNN algorithm implemented in the batchelor package (Haghverdi et al., 2018) (version 1.10.0) for integration of all samples.

Automatic cell type annotation was performed with a public human PBMC reference using Azimuth (version 0.5.0). Parent cell type lineages were identified including T/NK cells, B cells, and innate cells. Individual cell types in each subset were further annotated based on marker genes identified using scran’s ‘findMarkers’ function, and iterations of manual cluster refinement and assignment.

Differential gene expression analysis was performed with edgeR (Chen et al., 2025) (version 4.8.2) and limma (Ritchie et al., 2015) (version 3.66.0) on pseudo-bulk samples generated by summing counts for each cell type (Tung et al., 2017). Heteroscedasticity in the gene counts was modelled with limma’s voomWithQualityWeights function before fitting a linear model adjusting for covariates sex and batch, and using empirical Bayes moderation of *t*-statistics (Smyth, 2004) to assess differential expression over continuous age. P-values were adjusted using the Benjamini-Hochberg method (Benjamini and Hochberg, 1995) and an adjusted p-value threshold of 0.05 was used to identify significant differentially expressed genes. Over-representation analysis was then performed to identify Reactome (Milacic et al., 2024), MSigDB (Liberzon et al., 2015), WikiPathways (Agrawal et al., 2024), and KEGG (Kanehisa and Goto, 2000) pathways over-represented in these significant gene sets, using clusterProfiler (Wu et al., 2021) (version 4.18.4) and gprofiler2 (Kolberg et al., 2020; Raudvere et al., 2019) (version 0.2.4).

Differential composition was also performed, using sccomp (Mangiola et al., 2023) (version 2.5.0) to model cell type proportions over continuous age, additionally adjusting for covariates sex and batch. Cell population proportions were also compared across age groups (1–5, 6–10 and 11–16 years) using Kruskal–Wallis tests, followed by Dunn’s post-hoc pairwise comparisons. P-values were adjusted for multiple comparisons using the Benjamini-Hochberg method (Benjamini and Hochberg, 1995) with an adjusted P-value (FDR) <0.05 considered statistically significant.

Data and code availability will be released upon publication. Single cell data will be available for download on CELLxGENE and code will be made available via GitHub.

### Olink Proteomics and data analysis

Cryopreserved plasma samples were thawed and centrifuged (1000 × g, 10 min, 4 °C) to remove debris, then shipped on dry ice to Novogene (Singapore). Proteomic profiling was performed using the Olink Reveal panel (Olink Proteomics, Uppsala, Sweden), which targets 1,033 immune-related proteins via Proximity Extension Assay (PEA), according to the manufacturer’s instructions without modification. Protein abundance was quantified by next-generation sequencing and reported as normalised protein expression (NPX) values, with normalisation performed per plate. Details related to the samples included in each plate are provided in Supplementary Table 6.

Technical variation attributable to assay plate was assessed by testing associations between PCA scores and plate. Batch effects associated with plate were subsequently corrected using the ComBat algorithm implemented in the sva R package. Plate was specified as the batch variable, with sex and continuous age included as biological covariates in the ComBat model.

Differential protein expression analysis was performed with limma (Ritchie et al., 2015) (version 3.66.0). A linear model fitted for continuous age and adjusting for sex, and using empirical Bayes moderation of *t*-statistics (Smyth, 2004) to assess differential expression over age. P-values were adjusted using the Benjamini-Hochberg method (Benjamini and Hochberg, 1995) and an adjusted p-value threshold of 0.05 was used to identify significant differentially expressed genes. Over-representation analysis was then performed to identify Reactome (Milacic et al., 2024), MSigDB (Liberzon et al., 2015), WikiPathways (Agrawal et al., 2024), and KEGG (Kanehisa and Goto, 2000) pathways over-represented in these significant gene sets, (Wu et al., 2021) (version 4.18.4) and gprofiler2 (Kolberg et al., 2020; Raudvere et al., 2019) (version 0.2.4). The camera function from limma was also used to perform Gene Set Enrichment Analysis (GSEA) with all proteins (to test whether the proteins in MSigDB Hallmark pathways were highly ranked for differential expression relative to other proteins.) Cross-platform concordance of age-associated protein expression was assessed for proteins measured using both Olink and Bio-Plex platforms. Bio-Plex measurements were performed on plasma samples from the same participants and have been previously published by our group, with results publicly available (Shanthikumar et al., 2025a). Differential protein expression was analysed independently for each platform using the same modelling approach described above. For proteins measured on both platforms, age-associated regression coefficients were extracted from the respective analyses and compared to assess concordance in the direction and magnitude of age-associated changes. Pearson correlation was used to evaluate the correlation between regression coefficients obtained from the two platforms.

## Ethics statement

The studies involving human participants were reviewed and approved by Royal Children’s Hospital Human Research Ethics Committee (HREC 88144). Written informed consent to participate in the studies was provided by the participants’ legal guardian/next of kin.

## Acknowledgements

We thank the children and parents who participated in our studies, without whom this work would not exist. This work was funded by Chan Zuckerberg Initiative Single-Cell Biology Grant (2021–237883).

## REFERENCES

Agrawal, A., Balci, H., Hanspers, K., and, et al. (2024). WikiPathways 2024: next generation pathway database. Nucleic acids research 52, D679–D689.

Benjamini, Y., and Hochberg, Y. (1995). Controlling the False Discovery Rate - a Practical and Powerful Approach to Multiple Testing. J R Stat Soc B 57, 289–300.

Bergström, S., Björkander, S., Bueno Álvez, M., Kebede Merid, S., Danielsson, H., Bergström, A., Kull, I., Merritt, A.-S., Edfors, F., Klevebro, S., et al. (2026). Longitudinal protein profiling of blood during childhood into early adulthood. Nat Commun 17, 3700.

Bradford, H.F., McDonnell, T.C.R., Stewart, A., Skelton, A., Ng, J., Baig, Z., Fraternali, F., Dunn-Walters, D., Isenberg, D.A., Khan, A.R., et al. (2024). Thioredoxin is a metabolic rheostat controlling regulatory B cells. Nature Immunology 25, 873–885.

Carter, M.J., Carrol, E.D., Ranjit, S., Mozun, R., Kissoon, N., Watson, R.S., and Schlapbach, L.J. (2024). Susceptibility to childhood sepsis, contemporary management, and future directions. The Lancet Child & Adolescent Health 8, 682–694.

Chen, Y., Chen, L., Lun, A.T.L., and Baldoni, P.L. (2025). edgeR v4: powerful differential analysis of sequencing data with expanded functionality and improved support for small counts and larger datasets. Nucleic acids research 53, gkaf018.

Cujba, A.-M., Aguilar-Fernandez, S., Antoinette, A., Said, W., Mueller, M.F., Kock, K.H., Nestor, J., Sonthalia, R., Buyamin, E.V., Rawat, P., et al. (2026). A Community-Driven Single-Cell PBMC Reference Integrating Landmark Datasets Spanning Health and Disease. bioRxiv, 2026.2009.2021.749940.

Dockrell, D.H. (2003). The multiple roles of Fas ligand in the pathogenesis of infectious diseases. Clinical Microbiology and Infection 9, 766–779.

Germain, P.L., Lun, A., Garcia Meixide, C., Macnair, W., and Robinson, M.D. (2021). Doublet identification in single-cell sequencing data using scDblFinder. F1000Research 10, 979.

Glynn, J.R., and Moss, P.A.H. (2020). Systematic analysis of infectious disease outcomes by age shows lowest severity in school-age children. Scientific Data 7, 329.

Green, C.A., Sande, C.J., de Lara, C., Thompson, A.J., Silva-Reyes, L., Napolitano, F., Pierantoni, A., Capone, S., Vitelli, A., Klenerman, P., et al. (2018). Humoral and cellular immunity to RSV in infants, children and adults. Vaccine 36, 6183–6190.

Haghverdi, L., Lun, A.T.L., Morgan, M.D., and Marioni, J.C. (2018). Batch effects in single-cell RNA-sequencing data are corrected by matching mutual nearest neighbors. Nat Biotechnol 36, 421–427.

Jensen, K., Brusletto, B.S., Aass, H.C., Olstad, O.K., Kierulf, P., and Gautvik, K.M. (2013). Transcriptional profiling of mRNAs and microRNAs in human bone marrow precursor B cells identifies subset- and age-specific variations. PLoS One 8, e70721.

Kanehisa, M., and Goto, S. (2000). KEGG: Kyoto Encyclopedia of Genes and Genomes. Nucleic acids research 28, 27–30.

Kleiner, G., Marcuzzi, A., Zanin, V., Monasta, L., and Zauli, G. (2013). Cytokine Levels in the Serum of Healthy Subjects. Mediators of Inflammation 2013, 434010.

Koch, C.M., Prigge, A.D., Anekalla, K.R., Shukla, A., Do Umehara, H.C., Setar, L., Chavez, J., Abdala-Valencia, H., Politanska, Y., Markov, N.S., et al. (2022). Age-related Differences in the Nasal Mucosal Immune Response to SARS-CoV-2. American journal of respiratory cell and molecular biology 66, 206–222.

Kolberg, L., Raudvere, U., Kuzmin, I., Vilo, J., and Peterson, H. (2020). gprofiler2 – an R package for gene list functional enrichment analysis and namespace conversion toolset g:Profiler. F1000Research 9, ELIXIR-709.

Liberzon, A., Birger, C., Thorvaldsdóttir, H., Ghandi, M., Mesirov, J.P., and Tamayo, P. (2015). The Molecular Signatures Database (MSigDB) hallmark gene set collection. Cell Syst 1, 417–425.

Loske, J., Röhmel, J., Lukassen, S., Stricker, S., Magalhães, V.G., Liebig, J., Chua, R.L., Thürmann, L., Messingschlager, M., Seegebarth, A., et al. (2022). Pre-activated antiviral innate immunity in the upper airways controls early SARS-CoV-2 infection in children. Nat Biotechnol 40, 319–324.

Ludwig, K., Huppertz, T., Radsak, M., and Gouveris, H. (2022). Cellular Immune Dysfunction in Obstructive Sleep Apnea. Front Surg 9, 890377.

Lun, A.T., Bach, K., and Marioni, J.C. (2016a). Pooling across cells to normalize single-cell RNA sequencing data with many zero counts. Genome Biol 17, 75.

Lun, A.T., McCarthy, D.J., and Marioni, J.C. (2016b). A step-by-step workflow for low-level analysis of single-cell RNA-seq data with Bioconductor. F1000Research 5, 2122.

Mangiola, S., Roth-Schulze, A.J., Trussart, M., Zozaya-Valdés, E., Ma, M., Gao, Z., Rubin, A.F., Speed, T.P., Shim, H., and Papenfuss, A.T. (2023). sccomp: Robust Differential Composition and Variability Analysis for Single-Cell Data. P Natl Acad Sci USA 120, e2203828120.

Mazur, N.I., Caballero, M.T., and Nunes, M.C. (2024). Severe respiratory syncytial virus infection in children: burden, management, and emerging therapies. The Lancet 404, 1143–1156.

McCarthy, D.J., Campbell, K.R., Lun, A.T., and Wills, Q.F. (2017). Scater: pre-processing, quality control, normalization and visualization of single-cell RNA-seq data in R. Bioinformatics 33, 1179–1186.

Milacic, M., Beavers, D., Conley, P., and, et al. (2024). The Reactome Pathway Knowledgebase 2024. Nucleic acids research 52, D672–D678.

Muri, J., and Kopf, M. (2023). The thioredoxin system: Balancing redox responses in immune cells and tumors. Eur J Immunol 53, e2249948.

Neeland, M.R., Andorf, S., Manohar, M., Dunham, D., Lyu, S.C., Dang, T.D., Peters, R.L., Perrett, K.P., Tang, M.L.K., Saffery, R., et al. (2020). Mass cytometry reveals cellular fingerprint associated with IgE+ peanut tolerance and allergy in early life. Nat Commun 11, 1091.

Nehar-Belaid, D., Thibodeau, A., Eroglu, A., Marches, R., Eryilmaz, G., Grabauskas, T., Trinity, L., Unutmaz, D., Verschoor, C.P., Gu, J., et al. (2026). Single-cell map of the healthy human immune system across the lifespan reveals unique infant immune signatures. Nat Commun 17.

Ni, J., Huang, Y., Li, C., Yin, Q., and Ying, J. (2023). Beyond ENO1, emerging roles and targeting strategies of other enolases in cancers. Mol Ther Oncolytics 31, 100750.

Peters, R.L., Soriano, V.X., Allen, K.J., Tang, M.L.K., Perrett, K.P., Lowe, A.J., Wijesuriya, R., Parker, K.M., Loke, P., Dharmage, S.C., et al. (2024). The Prevalence of IgE-Mediated Food Allergy and Other Allergic Diseases in the First 10 Years: The Population-Based, Longitudinal HealthNuts Study. The journal of allergy and clinical immunology In practice.

Pinti, M., Troiano, L., Nasi, M., Bellodi, C., Ferraresi, R., Mussi, C., Salvioli, G., and Cossarizza, A. (2004). Balanced Regulation of mRNA Production for Fas and Fas Ligand in Lymphocytes From Centenarians. Circulation 110, 3108–3114.

Raudvere, U., Kolberg, L., Kuzmin, I., Arak, T., Adler, P., Peterson, H., and Vilo, J. (2019). g:Profiler: a web server for functional enrichment analysis and conversions of gene lists (2019 update). Nucleic acids research 47, W191–w198.

Ritchie, M.E., Phipson, B., Wu, D., and, et al. (2015). limma powers differential expression analyses for RNA-sequencing and microarray studies. Nucleic acids research 43, e47.

Schneider, W.M., Chevillotte, M.D., and Rice, C.M. (2014). Interferon-stimulated genes: a complex web of host defenses. Annu Rev Immunol 32, 513–545.

Setar, L., and Coates, B. (2026). Age-Dependent Differences in the Antiviral Response of the Respiratory Epithelium. Viruses 18.

Shanthikumar, S., Gubbels, L., Davies, K., Walker, H., Wong, A.T.C., Levi, E., Saffery, R., Ranganathan, S., and Neeland, M.R. (2025a). Highly multiplexed cytokine analysis of bronchoalveolar lavage and plasma reveals age-related dynamics and correlates of inflammation in children. Mucosal Immunol 18, 380–389.

Shanthikumar, S., Gubbels, L., Davies, K., Walker, H., Wong, A.T.C., Maksimovic, J., Oshlack, A., Saffery, R., Levi, E., Ranganathan, S.C., et al. (2025b). Cross-tissue, age-specific flow cytometry reference for immune cells in airway and blood of children. J Allergy Clin Immunol 155, 1002–1014.

Simon, A.K., Hollander, G.A., and McMichael, A. (2015). Evolution of the immune system in humans from infancy to old age. Proceedings Biological sciences / The Royal Society 282, 20143085.

Singh, M., Thakur, M., Mishra, M., Yadav, M., Vibhuti, R., Menon, A.M., Nagda, G., Dwivedi, V.P., Dakal, T.C., and Yadav, V. (2021). Gene regulation of intracellular adhesion molecule-1 (ICAM-1): A molecule with multiple functions. Immunol Lett 240, 123–136.

Smyth, G.K. (2004). Linear models and empirical bayes methods for assessing differential expression in microarray experiments. Stat Appl Genet Mol Biol 3, Article3.

Takahashi, H., Nomura, H., Iriki, H., Kubo, A., Isami, K., Mikami, Y., Mukai, M., Sasaki, T., Yamagami, J., Kudoh, J., et al. (2021). Cholesterol 25-hydroxylase is a metabolic switch to constrain T cell-mediated inflammation in the skin. Science immunology 6, eabb6444.

Taylor, D.M., Aronow, B.J., Tan, K., Bernt, K., Salomonis, N., Greene, C.S., Frolova, A., Henrickson, S.E., Wells, A., Pei, L., et al. (2019). The Pediatric Cell Atlas: Defining the Growth Phase of Human Development at Single-Cell Resolution. Developmental Cell 49, 10–29.

Tung, P.Y., Blischak, J.D., Hattler, J.B., and, et al. (2017). Batch effects and the effective design of single-cell gene expression studies. Scientific reports 7, 39921.

Wang, Y., Li, R., Tong, R., Chen, T., Sun, M., Luo, L., Li, Z., Chen, Y., Zhao, Y., Zhang, C., et al. (2025). Integrating single-cell RNA and T cell/B cell receptor sequencing with mass cytometry reveals dynamic trajectories of human peripheral immune cells from birth to old age. Nature Immunology 26, 308–322.

Wu, T., Hu, E., Xu, S., Chen, M., Guo, P., Dai, Z., Feng, T., Zhou, L., Tang, W., Zhan, L., et al. (2021). clusterProfiler 4.0: A universal enrichment tool for interpreting omics data. Innovation (Camb) 2, 100141.

Yoshida, M., Worlock, K.B., Huang, N., Lindeboom, R.G.H., Butler, C.R., Kumasaka, N., Dominguez Conde, C., Mamanova, L., Bolt, L., Richardson, L., et al. (2022). Local and systemic responses to SARS-CoV-2 infection in children and adults. Nature 602, 321–327.

Zeleke, B.M., Lowe, A.J., Dharmage, S.C., Lopez, D.J., Koplin, J.J., Peters, R.L., Soriano, V.X., Tang, M.L.K., Walters, E.H., Varigos, G.A., et al. (2023). Epidemiology of eczema in South-Eastern Australia. Australas J Dermatol 64, e41–e50.

Zheng, G.X.Y., Terry, J.M., Belgrader, P., Ryvkin, P., Bent, Z.W., Wilson, R., Ziraldo, S.B., Wheeler, T.D., McDermott, G.P., Zhu, J., et al. (2017). Massively parallel digital transcriptional profiling of single cells. Nat Commun 8, 14049.

