## Supplementary Figures for "Age-associated remodelling of peripheral immune cell states and circulating inflammatory proteins in childhood"

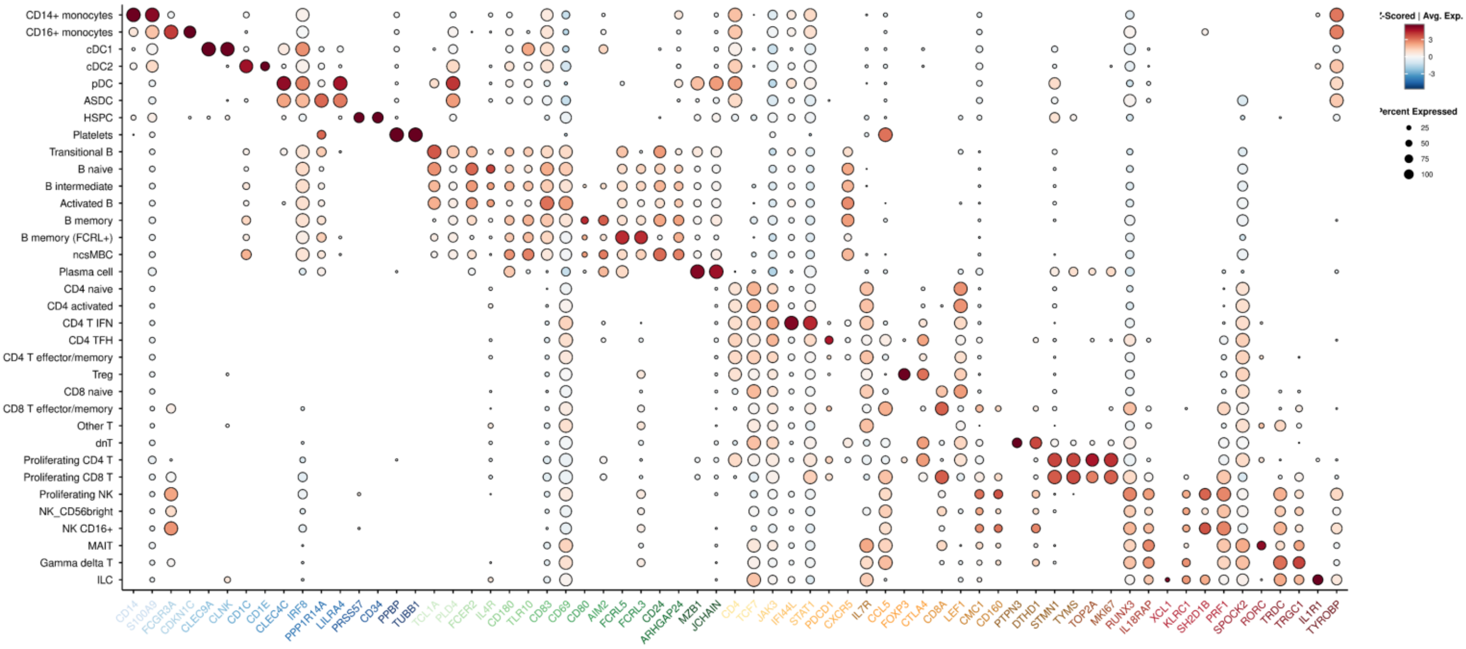


**Supplementary Figure 1. Marker gene expression supporting cell population annotation.** Selected marker genes used to annotate cell populations identified by scRNA-seq. Dot colour represents average gene expression, and dot size indicates the percentage of cells expressing each gene. Genes are coloured according to their associated cell population.

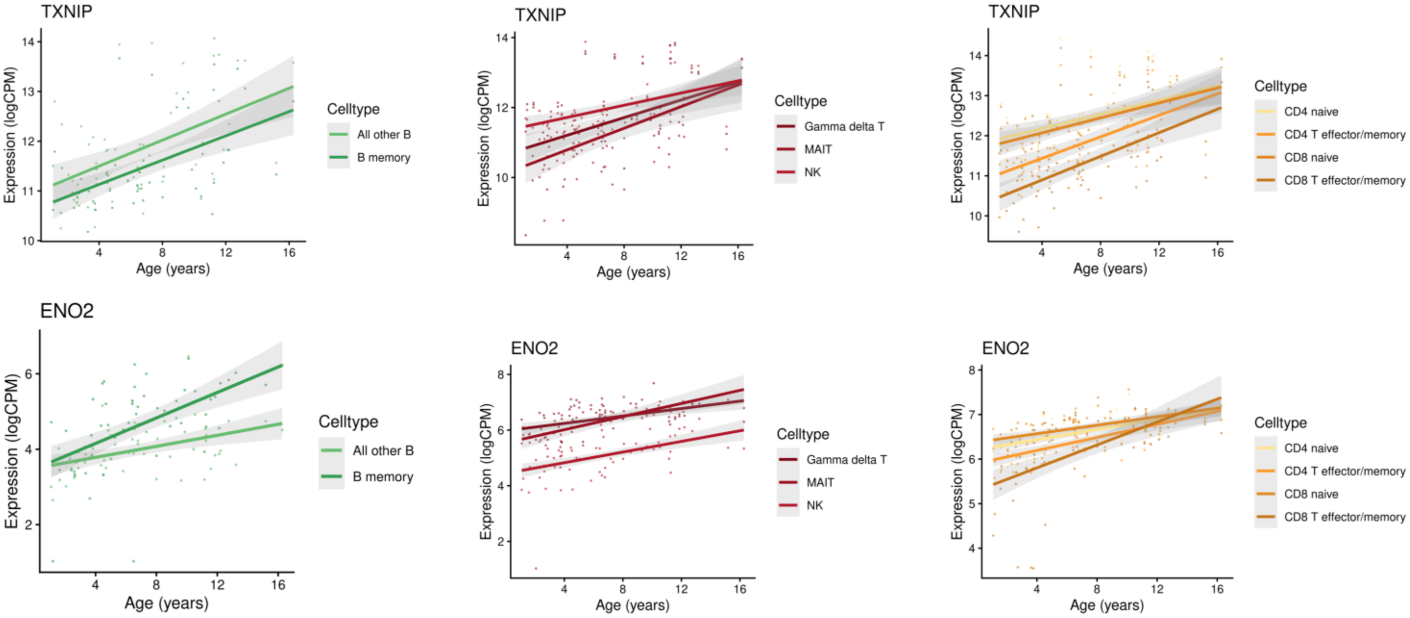


**Supplementary Figure 2. Consistent age-associated upregulation of metabolic and redox regulatory genes across immune cell populations.** *TXNIP* and *ENO2* expression increased with age across nine immune cell populations. Differential gene expression was assessed using pseudobulk analysis, with FDR-adjusted $p < 0.05$ considered statistically significant.
